# Programmed Peroxisome Remodeling Controls the Timing of Explosive Trap Morphogenesis

**DOI:** 10.64898/2026.12.11.773204

**Authors:** Chenyu Liu, Jinyuan Kang, Liao Zhang, Ying Deng, Zirui Zou, Yani Fan, Meichun Xiang, Jie Fan, Shunxian Wang, Xingzhong Liu

## Abstract

Rapid morphogenetic transitions require cells to establish a specialized physiological state before undergoing dramatic changes in shape. Constricting ring (CR) cells of nematode-trapping fungi provide an extreme example: they inflate within 0.1–1 s but require prolonged maturation before acquiring full predatory competence. Here, using *Drechslerella dactyloides*, we identify programmed peroxisome remodeling as a developmental mechanism that controls the timing of explosive trap morphogenesis. Reactive oxygen species (ROS) are required during CR development, and depletion of ROS disrupts ring formation, delays maturation, and reduces inflation efficiency. Transcriptomic analyses reveal coordinated activation of peroxisome biogenesis, fission, and ROS-associated pathways during CR maturation. Live-cell imaging further reveals a stereotyped peroxisome remodeling program in developing CR cells, characterized by de novo biogenesis, transient enlargement into giant peroxisomes, PEX11-dependent fission into punctate organelles, and loss of detectable RFP-PTS1 signal. Disrupting peroxisome fission elevates ROS levels, accelerates CR maturation, promotes premature acquisition of trapping competence, and enhances early inflation capacity. These findings establish peroxisome remodeling as a developmental checkpoint that sets the physiological state required for explosive morphogenesis. More broadly, our study reveals how programmed organelle dynamics can control developmental timing by coupling metabolic state to rapid cellular transformation.

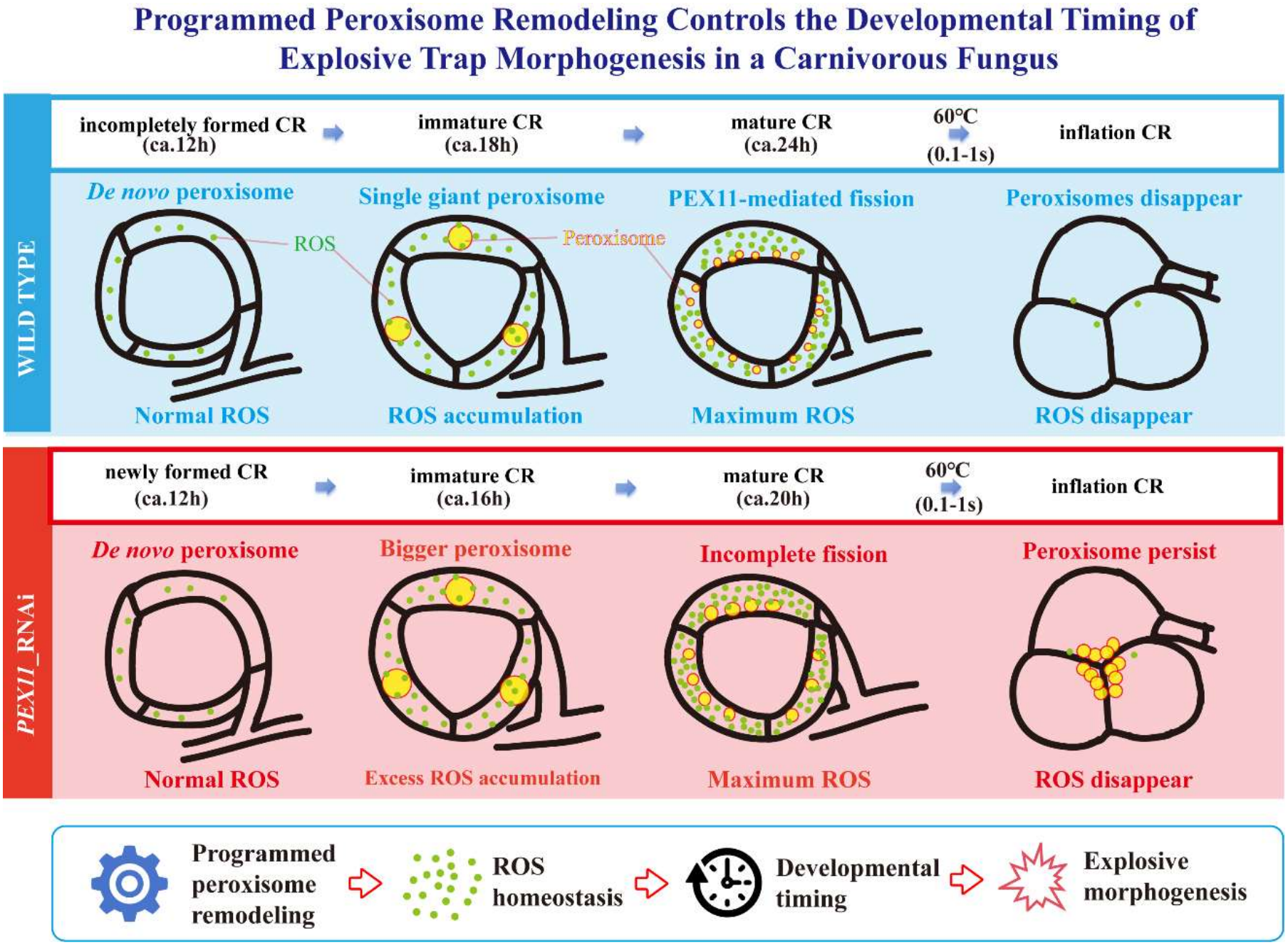
Graphic abstract.

## Introduction

How cells prepare for massive changes in shape and architecture that occur within seconds remains a fundamental question in cell biology. Such ultrafast morphogenetic transitions cannot be achieved solely through immediate mechanical responses; rather, they require developmental programs that establish the structural and physiological state necessary for rapid transformation. The constricting ring (CR) of nematode-trapping fungi (NTFs) provides an exceptional system for studying how such developmental preparation enables explosive cellular morphogenesis. In the carnivorous fungus *Drechslerella dactyloides*, three specialized ring cells inflate within 0.1–1 s following mechanical stimulation by a passing nematode, generating sufficient force to immobilize prey before penetration and digestion(Y. Chen et al., 2023; Yang et al., 2007). Yet newly formed CRs are initially unable to inflate. Instead, they undergo an extended maturation period during which they acquire the structural and physiological competence required for rapid expansion(Chen et al., 2022; Fan et al., 2021; Liu et al., 2012). Upon stimulation, ring cell volume increases approximately threefold, plasma membrane area expands by nearly 50%, and the central vacuole rapidly enlarges to occupy most of the cell volume.(Y. Chen et al., 2023) Although the structural and biomechanical basis of CR inflation has been extensively investigated, how CR cells acquire predatory competence and how the timing of this transition is controlled remain poorly understood(Muller, 1958).

Reactive oxygen species (ROS) are increasingly recognized as developmental signals rather than simply by-products of aerobic metabolism. Their effects depend on their concentration, subcellular localization, and temporal dynamics, allowing ROS to regulate diverse cellular processes and developmental transitions(Gessler et al., 2007; Hong et al., 2024; Kim, 2014; Marschall and Tudzynski, 2016; Mittler, 2017; Rauf et al., 2024). In fungi, controlled ROS production contributes to hyphal differentiation, sclerotial development, and infection-related morphogenesis(Li et al., 2024; Wang et al., 2018). Our preliminary observations revealed that ROS progressively accumulate during CR maturation but decline rapidly after ring inflation, suggesting that redox dynamics are tightly coupled to trap development. However, whether ROS actively regulate the acquisition of CR competence or instead reflect metabolic changes associated with maturation remains unknown.

Peroxisomes are key regulators of intracellular redox homeostasis because they both generate and detoxify ROS through metabolic and antioxidant pathways, including fatty acid β-oxidation and catalase-mediated peroxide removal(Liu et al., 2019, 2025; Okumoto et al., 2020; Sandalio and Romero-Puertas, 2015; Schrader and Fahimi, 2008; Sheng et al., 2014). Importantly, peroxisomes are not static metabolic compartments but highly dynamic organelles whose abundance, morphology, and distribution are remodeled in response to developmental and environmental cues(Mano et al., 2002; Takano-Rojas et al., 2016). They can be generated *de novo* or proliferate through division of preexisting organelles, with the membrane-remodeling factor PEX11 playing a central role in peroxisome fission(Honsho et al., 2016; Huber et al., 2012; Kamisugi et al., 2016; Titorenko et al., 2000). Peroxisome dynamics are well established as mechanisms of metabolic adaptation and stress responses across eukaryotes, but whether programmed remodeling of peroxisomes can establish a developmental state that determines the timing of specialized cellular behaviors remains largely unexplored.

Consistent with a potential developmental role, early ultrastructural studies identified electron-dense, peroxisome-like organelles associated preferentially with trapping structures of NTFs but rarely with vegetative hyphae(Heintz and Pramer, 1972; Nordbring-Hertz, 2004; Veenhuis et al., 1985, 1984; Zhou et al., 2026). These observations raise the possibility that peroxisomes are specifically remodeled during fungal predation. We therefore hypothesized that a programmed peroxisome remodeling program establishes the redox state required for CR maturation and thereby controls the timing of explosive trap morphogenesis.

Here, we identify a highly ordered peroxisome remodeling program during CR development in *D. dactyloides*. Peroxisomes undergo *de novo* formation, transient enlargement into giant organelles, PEX11-dependent fission into numerous punctate structures, and rapid loss of detectable peroxisomal signals following ring inflation. Perturbing this remodeling program alters intracellular ROS levels and profoundly changes the timing of CR maturation: inhibition of ROS production impairs ring development, whereas disruption of peroxisome fission elevates ROS, accelerates maturation, promotes premature acquisition of trapping competence, and enhances early inflation capacity. Together, these findings identify programmed peroxisome remodeling as a developmental mechanism that couples organelle dynamics and redox homeostasis to the timing of explosive cellular morphogenesis.

## Results

### ROS are required for CR development and acquisition of inflation competence

To determine whether ROS contribute to CR development, we reduced intracellular ROS levels using the antioxidant ascorbic acid. Treatment prior to trap induction inhibited CR formation in a concentration-dependent manner, with 4 mM ascorbic acid completely preventing trap development (Figure 1A). Thus, an appropriate intracellular ROS state is required for early CR morphogenesis.

**Figure 1.**
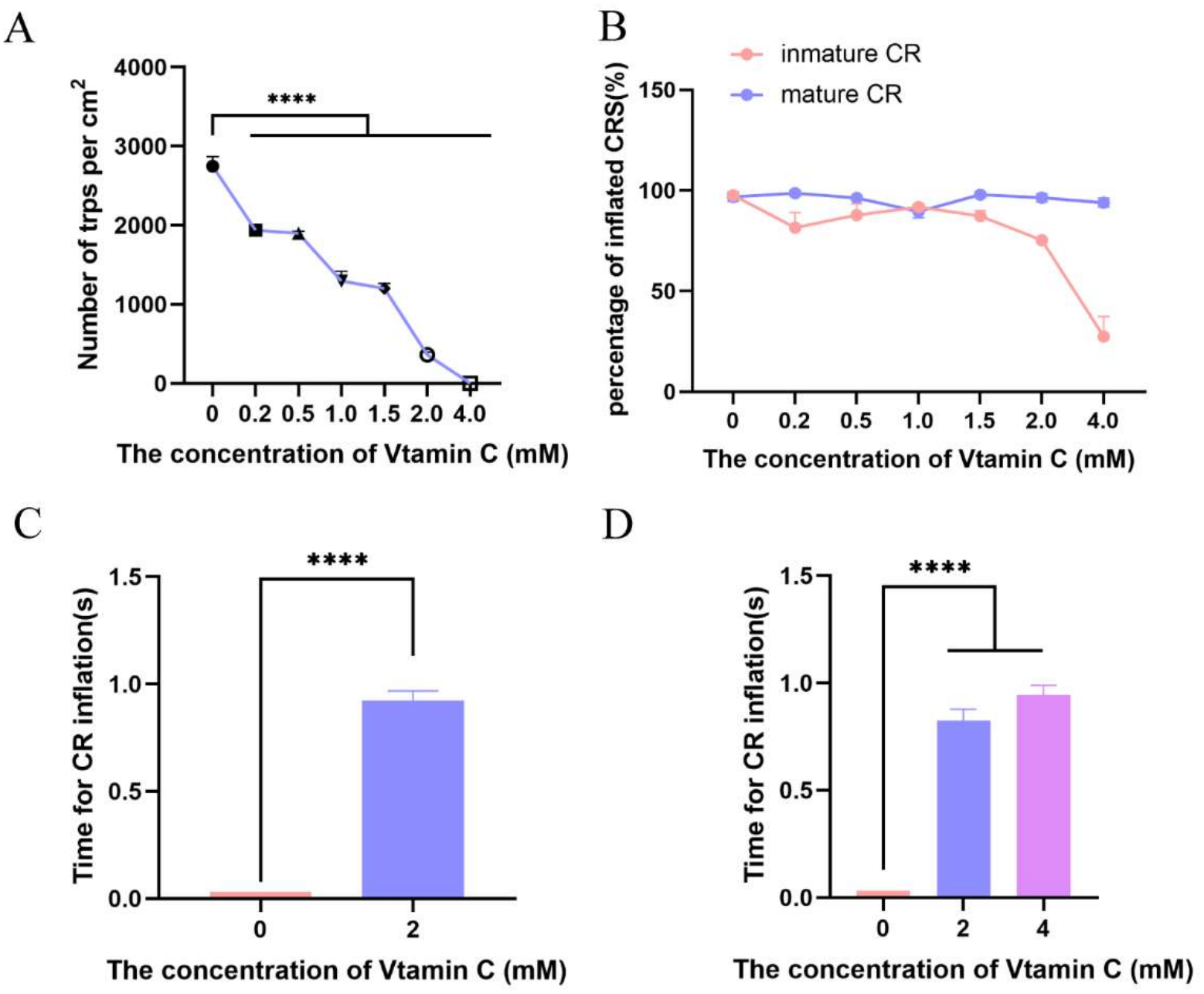
ROS is required throughout constricting ring development and inflation. (A) Number of CR produced was quantified after 24 h of treatment with various concentrations of vitamin C (0, 0.2, 0.5, 1, 1.5, 2, and 4 mM) at 0 h of nematode induction (one-way ANOVA with Tukey’s multiple comparisons test, F (6, 35) = 153.5, P < 0.0001). (B) Percentage of inflated CR was quantified after 24 h of treatment with various concentrations of vitamin C (0, 0.2, 0.5, 1, 1.5, 2, and 4 mM) (concentration of vitamin C: F (6, 28) = 18.02, P < 0.0001; stage of CR: F (1, 28) = 63.99, P < 0.0001; concentration of vitamin C × stage of CR: F (6, 28) = 16.78, P < 0.0001) across constricting ring development. Two-way ANOVA with Sidak’s correction. (C) Inflation time of CR was measured after 24 h of treatment with various concentrations of vitamin C (0 and 2 mM) at 18 h of nematode induction (n = 10; two-tailed unpaired Student’s t-test). (D) Inflation time of CR was measured after 24 h of treatment with various concentrations of vitamin C (0, 2, and 4 mM) at 48 h of nematode induction (one-way ANOVA with Tukey’s multiple comparisons test, F (2, 27) = 149.6, P < 0.0001).

We next asked whether ROS also influence the acquisition and execution of inflation competence. ROS depletion in immature CRs significantly reduced the proportion of rings capable of inflation, whereas mature CRs retained substantial inflation capacity following antioxidant treatment (Figure 1B). However, antioxidant treatment markedly impaired inflation kinetics at both developmental stages. Thermally induced inflation, which normally occurred within approximately 0.03 s, was delayed to nearly 1 s following treatment with ascorbic acid (Figure 1C and D). These findings indicate that ROS contribute both to the developmental acquisition of inflation competence and to the rapid execution of CR inflation.

### Peroxisome-associated programs are activated during CR maturation

We next asked how intracellular ROS homeostasis is regulated during CR development. We profiled the expression of peroxisome-associated genes across five stages of the predatory cycle and identified 56 putative peroxisomal genes in *D. dactyloides* (Tables S1 and S2). Hierarchical clustering revealed extensive stage-dependent transcriptional remodeling, with the most pronounced changes occurring during CR maturation (Figure 2A).

**Figure 2.**
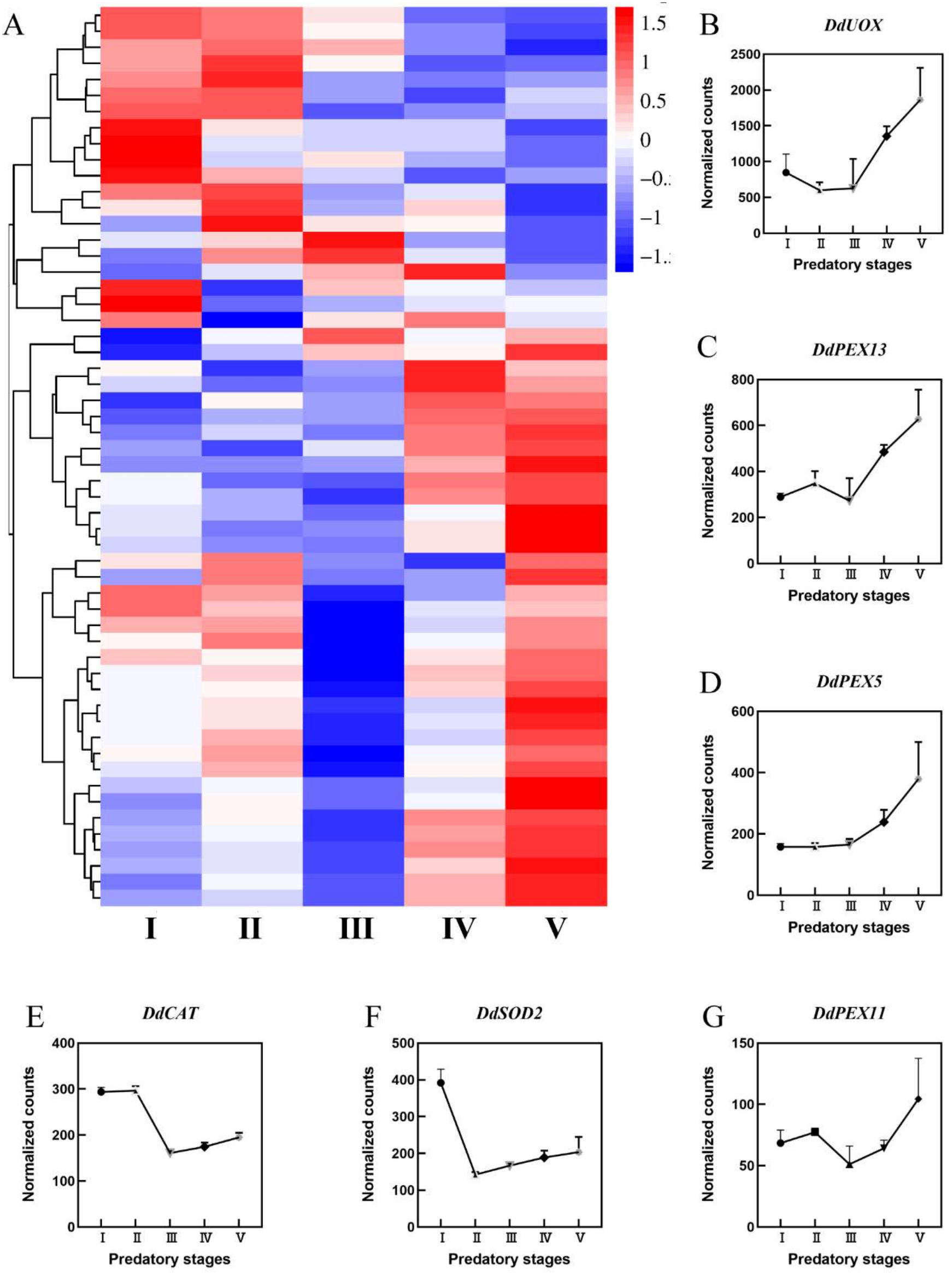
Peroxisome remodeling is transcriptionally activated during constricting ring maturation. (A) Heatmap of peroxisome-related gene expression at five time points (I=0 h, II=6 h, III=12 h, IV=24 h, and V=48 h). (B) Transcriptomic expression of *DdUOX* across different predation stages of *Drechslerella dactyloides*. (C) Transcriptomic expression of *DdPEX13* across different predation stages of *D. dactyloides*. (D) Transcriptomic expression of *DdPEX5* across different predation stages of *D. dactyloides.* (E) Transcriptomic expression of *DdCAT* across different predation stages of *D. dactyloides*. (F) Transcriptomic expression of *DdSOD2* across different predation stages of *D. dactyloides.* (G) Transcriptomic expression of DdPEX11 across different predation stages of *D. dactyloides*.

Genes involved in peroxisome biogenesis, including *PEX5* and *PEX13*, and genes associated with ROS metabolism, including *UOX*, *CAT*, and *SOD2*, were coordinately upregulated during maturation (Figure 2B–F). Notably, *PEX11*, which encodes a conserved regulator of peroxisome fission, showed one of the strongest increases among peroxisome-associated genes (Figure 2G). Thus, the transition toward inflation competence is accompanied by coordinated transcriptional activation of peroxisome biogenesis, remodeling, and ROS-regulatory pathways.

### CR cells undergo a programmed peroxisome remodeling cycle

To determine how peroxisomes are remodeled during CR development, we expressed the peroxisomal targeting sequence marker RFP-PTS1 and monitored living CR cells throughout maturation (Figure 3A). Peroxisomal organization changed dramatically as CRs progressed toward inflation competence. In newly formed CRs, PTS1-RFP fluorescence was predominantly diffuse throughout the cytoplasm, whereas during subsequent development it progressively condensed into a single enlarged peroxisomal structure that occupied a substantial fraction of the ring cell volume (Figure 3B and C).

**Figure 3.**
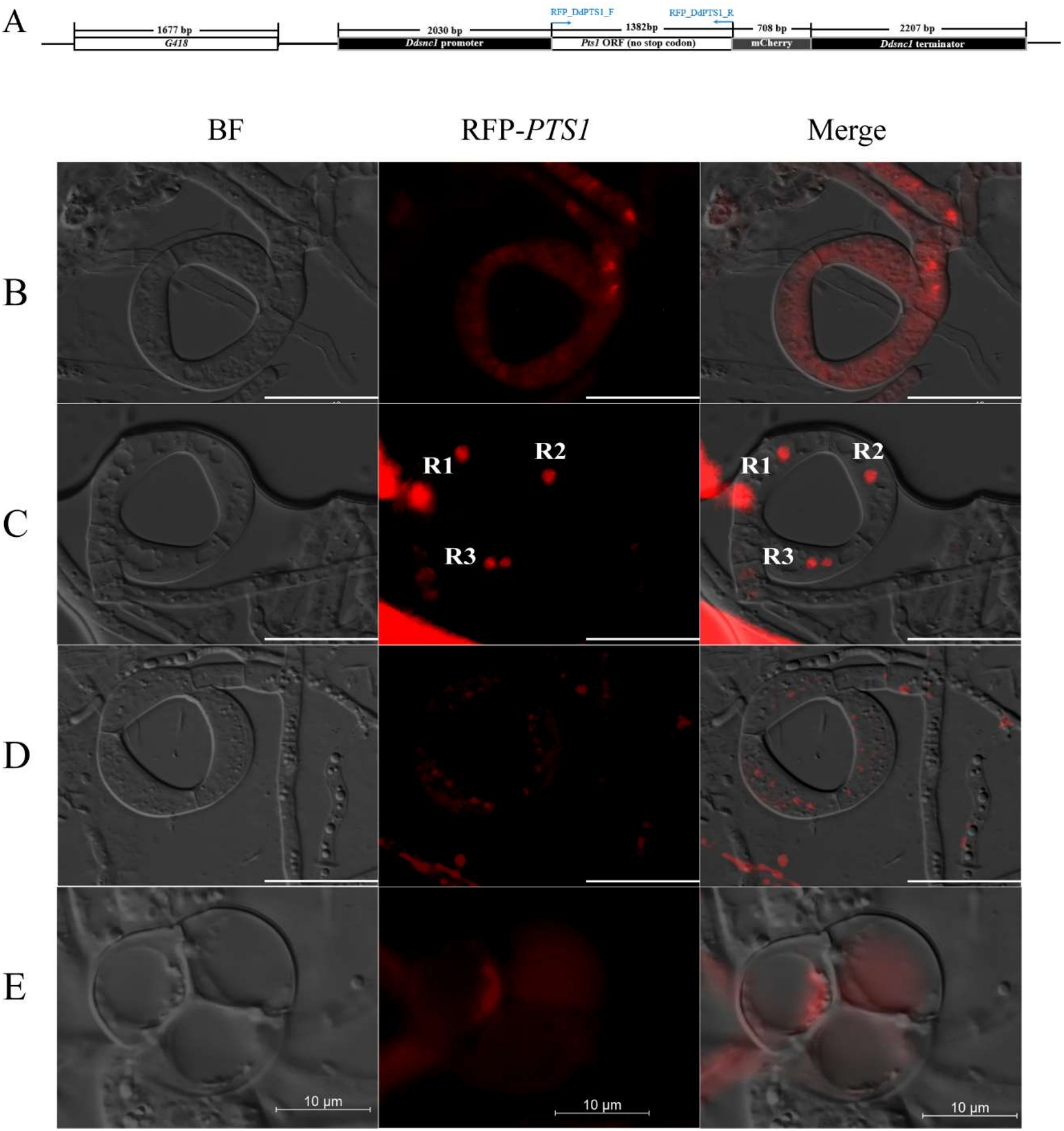
Constricting ring cells undergo a programmed cycle of peroxisome remodeling. (A) Construction strategy for RFP-PTS1 fluorescent labeling. (B) Peroxisomal morphology in ring cells at the newly formed CR stage. Scale bars, 10 µm (100×). (C) Peroxisomal morphology in ring cells (R1, R2, R3) during CR development. Scale bars, 10 µm (100×). (D) Peroxisomal morphology in ring cells at the mature CR stage. Scale bars, 10 µm (100×). (E) Peroxisomal morphology in ring cells at CR inflation stage. Scale bars, 10 µm (100×).

As maturation progressed, the enlarged peroxisome underwent extensive fragmentation, giving rise to numerous small punctate structures that accumulated predominantly beneath the plasma membrane (Figure 3D). This transition coincided temporally with acquisition of inflation competence. Following thermally induced inflation, peroxisomal fluorescence rapidly declined below the level of detection (Figure 3E), suggesting a rapid remodeling or turnover of the peroxisomal compartment after explosive morphogenesis.

Together, these observations reveal a stereotyped peroxisome remodeling program during CR development, characterized by organelle formation, transient enlargement, extensive fission, and rapid loss of detectable peroxisomal signal following inflation.

### PEX11 drives developmental peroxisome fission during CR maturation

To identify the molecular mechanism underlying developmental peroxisome remodeling, we focused on *PEX11*, whose expression increased strongly during CR maturation. We generated and validated a *PEX11* knockdown strain (Figure 4A and B) and examined peroxisome dynamics throughout trap development.

**Figure 4.**
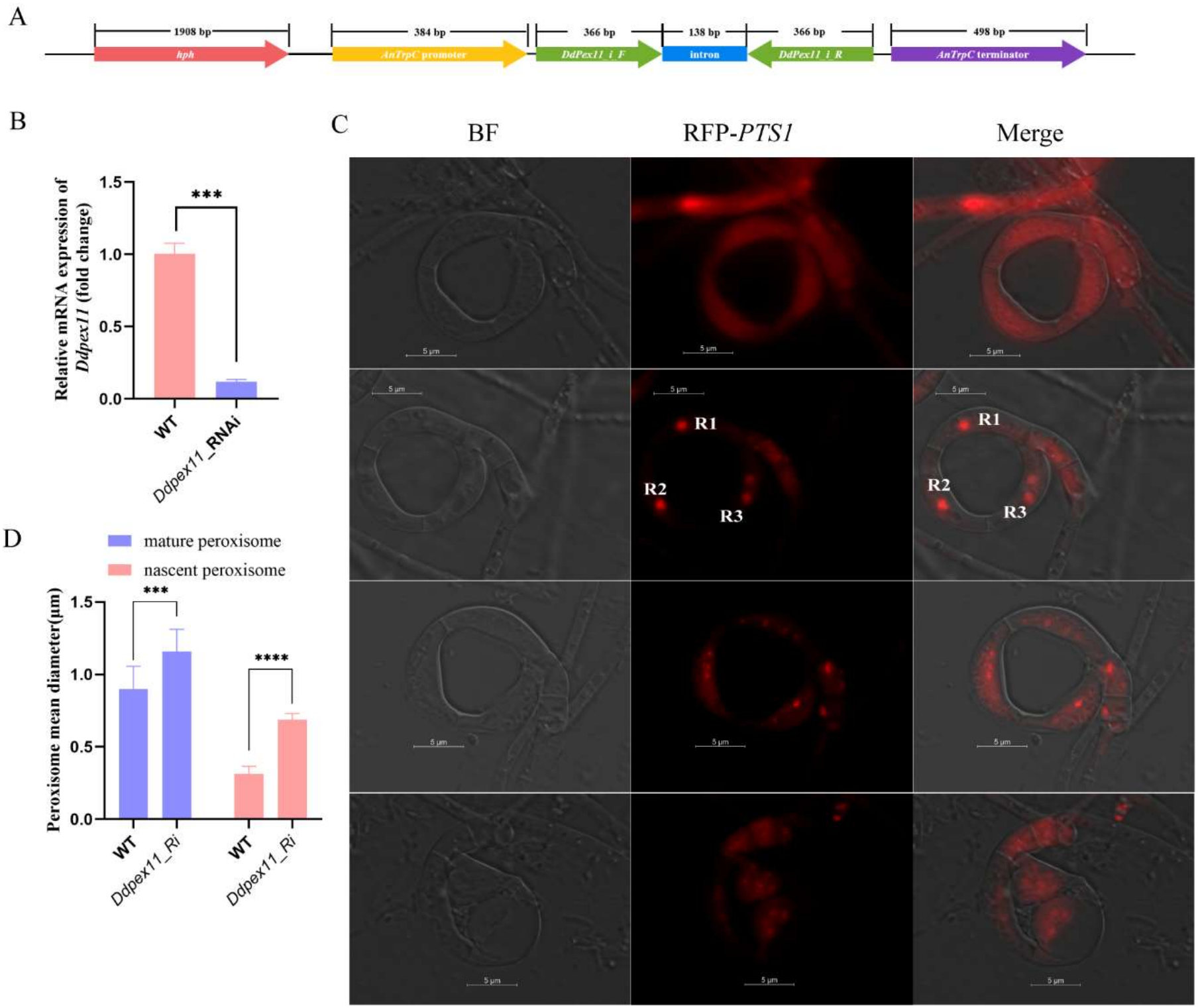
PEX11 drives developmental peroxisome remodeling. (A) Construction strategy for *Ddpex11*_Ri. (B) Relative expression levels of the *DdPex11* gene in *Ddpex11*_Ri (upper panel, n = 3). Two-tailed unpaired Student’s t-test. (C) Dynamic changes of peroxisomes in *Ddpex11*_Ri ring cells (R1, R2, R3) at successive stages of CR formation, development, maturation, and inflation (from top to bottom). Scale bars, 5 µm (100×). (D) Comparison of peroxisome diameters between *Ddpex11*_Ri and the wild-type strain at each developmental stage. Strain: F (1, 24) = 1.270, P=0.2709; Stage: F (1, 24) = 52.91, P<0.0001; Strain× Stage: F (1, 24) = 147.1, P<0.0001. Two-way ANOVA with Sidak’s correction.

In the knockdown strain, formation of the initial enlarged peroxisomal structures was largely preserved, whereas subsequent fission was severely impaired. Instead of generating numerous small punctate organelles, mature CR cells retained fewer but substantially enlarged peroxisomes (Figure 4C), resulting in a significant increase in peroxisome size compared with wild-type cells (Figure 4D). Moreover, whereas peroxisomal fluorescence rapidly declined after inflation in wild-type CRs, enlarged peroxisomes persisted following inflation in the PEX11 knockdown strain (Figure 4C).

Thus, PEX11 is specifically required for the fission step of the developmental peroxisome remodeling program and for its completion during CR maturation.

### Peroxisome remodeling shapes the developmental ROS trajectory

We next asked whether the peroxisome remodeling program is linked to the dynamic changes in intracellular ROS observed during CR development. Using a fluorescent ROS indicator, we found that ROS levels progressively increased during CR maturation and declined rapidly following thermally induced inflation (Figure 5A–D), revealing a defined developmental ROS trajectory.

**Figure 5.**
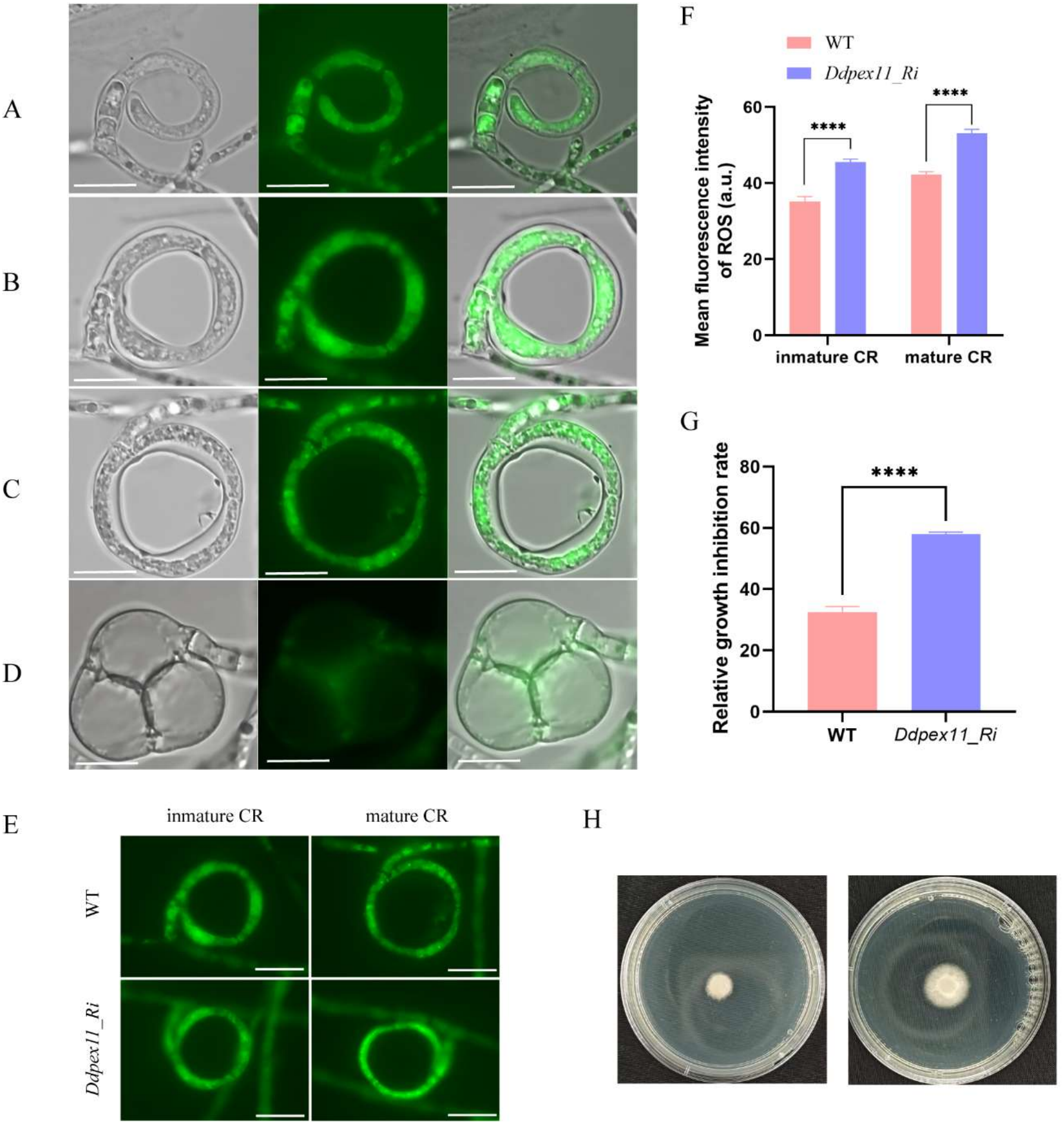
Peroxisome remodeling establishes ROS homeostasis during CR maturation. (A) Fluorescence imaging of ROS in incompletely formed CR of the wild-type strain. Scale bars, 10 µm (100×). (B) Fluorescence imaging of ROS in immature CR of the wild-type strain. Scale bars, 10 µm (100×). (C) Fluorescence imaging of ROS in mature CR of the wild-type strain. Scale bars, 10 µm (100×). (D) Fluorescence imaging of ROS following CR inflation in the wild-type strain. Scale bars, 10 µm (100×). (E) Fluorescence imaging of immature and mature CR in the wild-type and *Ddpex11*-Ri strains. Scale bars, 10 µm (100×). (F) Quantification of ROS levels in immature and mature CRs of *Ddpex11*_Ri and wild-type (WT) strains (CR: F (1, 12) = 50.82, P < 0.0001; Strain: F (1, 12) = 105.5, P < 0.0001; CR × Strain: F (1, 12) = 0.04837, P = 0.8296) across CR development. Two-way ANOVA with Sidak’s correction. (G) Relative growth inhibition rate of *Ddpex11*_Ri on potato dextrose agar (PDA) supplemented with 8 mM vitamin C (VC) at day 6 (data were analyzed using the two-tailed unpaired Student’s t test to compare distributions between the two groups; P< 0.0001; n = 4). (H) Colony morphology of *Ddpex11*-Ri on PDA supplemented with 8 mM VC at day 6.

Disruption of peroxisome remodeling markedly altered this trajectory. *PEX11* knockdown CRs exhibited significantly higher ROS levels than wild-type CRs at both immature and mature stages (Figure 5E and F). Consistent with elevated endogenous ROS levels, *PEX11* knockdown CRs were less sensitive to exogenous ROS scavenging by ascorbic acid (Figure 5G and H).

These results establish a functional link between PEX11-dependent peroxisome remodeling and developmental ROS homeostasis, with disruption of peroxisome fission shifting CR cells toward a higher-ROS state during maturation.

### Peroxisome remodeling controls the timing of trapping competence

We next asked whether the altered ROS state associated with impaired peroxisome remodeling affects the timing of CR functional maturation. The *PEX11* knockdown strain showed modest increases in vegetative growth and trap production compared with wild type (Figure 6A–C), indicating that loss of PEX11-dependent fission does not broadly impair fungal growth or trap formation.

**Figure 6.**
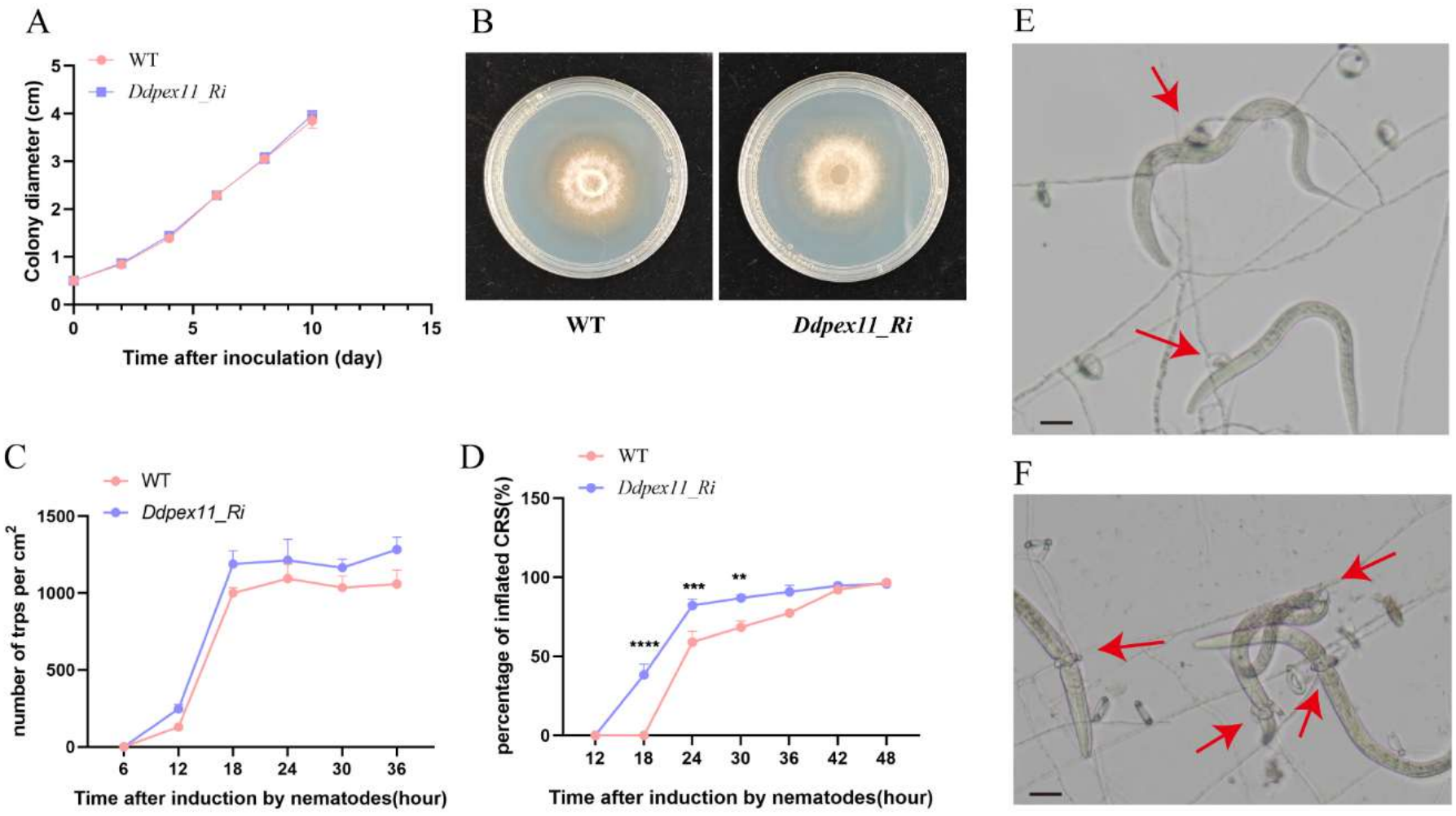
ROS homeostasis determines the developmental timing of trapping competence. (A) Growth curves of *Ddpex11*_Ri on potato dextrose agar (PDA) (right panel, n = 9). (B) Colony morphology of *Ddpex11*_Ri on PDA at day 10. (C) Trap density in *Ddpex11*_Ri (Time: F (5, 36) = 115.4, P < 0.0001; Strain: F (1, 36) = 9.991, P = 0.0032; Time × Strain: F (5, 36) = 0.5835, P = 0.7124) following nematode addition. Two-way ANOVA with Sidak’s correction. (D) Percentage of inflated CRs in *Ddpex11*_Ri (Time: F (6, 28) = 251.6, P < 0.0001; Strain: F (1, 28) = 56.34, P < 0.0001; Time × Strain: F (6, 28) = 9.013, P < 0.0001) following nematode addition. Two-way ANOVA with Sidak’s correction. (E) Nematode capture by the wild-type strain at 12 h post-induction, red arrow pointing to the inflated CR. Scale bars, 50 µm (10×). (F) Nematode capture by *Ddpex11*_Ri at 12 h post-induction, red arrow pointing to the inflated CR. Scale bars, 50 µm (10×).

The most pronounced phenotype emerged during early CR maturation. At 18–20 h after nematode induction, *PEX11* knockdown CRs exhibited significantly higher inflation frequencies than wild-type CRs, and functional trapping activity was detectable at developmental stages when wild-type CRs remained largely incompetent (Figure 6E and F). By later developmental stages, inflation frequencies converged between the two strains (Figure 6D).

Thus, disruption of PEX11-dependent peroxisome fission does not increase the ultimate inflation capacity of CRs but instead advances the onset of functional trapping competence. Together with the antioxidant experiments, these findings support a model in which regulated ROS homeostasis contributes to the timing of the transition from immature CRs to inflation-competent predatory structures.

## Discussion

The constricting ring (CR) of *Drechslerella dactyloides* provides an extreme example of developmental preparation preceding rapid cellular morphogenesis. Although the mechanical basis of explosive CR inflation has been extensively investigated, how ring cells acquire the physiological competence required for this ultrafast transition has remained poorly understood. Here, we identify programmed peroxisome remodeling as a developmental mechanism that regulates the timing of CR maturation. During development, peroxisomes undergo a stereotyped sequence of formation, transient enlargement, PEX11-dependent fission, and subsequent loss of detectable peroxisomal signal after inflation. Disrupting this remodeling program alters the developmental ROS trajectory, accelerates CR maturation, and advances the onset of trapping competence without increasing the ultimate inflation capacity of mature rings. These findings establish organelle remodeling as an active component of fungal developmental regulation and reveal a mechanism by which intracellular organelle dynamics can control the timing of rapid cellular morphogenesis.

Dynamic reorganization of intracellular organelles has emerged as a fundamental strategy for coordinating metabolic states with developmental programs(Chen et al., 2025; Mishra and Chan, 2016; Titorenko and Rachubinski, 2004). Remodeling of mitochondria, the endoplasmic reticulum, and vacuoles contribute to cellular differentiation and physiological adaptation across eukaryotes. Whether such organelle dynamics can directly regulate the development of specialized fungal structures, however, remains less well understood(Chen et al., 2016; Peraza-Reyes and Berteaux-Lecellier, 2013). Our findings extend this concept to peroxisomes and fungal predatory development. The close temporal association between peroxisome remodeling and acquisition of inflation competence, together with the effects of perturbing PEX11-dependent fission, supports a functional role for organelle remodeling in CR maturation rather than a purely consequential change associated with differentiation. More broadly, this raises the possibility that developmental remodeling of organelles contributes to the formation of other specialized fungal structures, including adhesive traps, appressoria, and penetration hyphae, although whether these systems use comparable mechanisms remains to be determined.

A central finding of this study is that peroxisome remodeling is linked to the developmental control of intracellular redox state. Previous studies of nematode-trapping fungi have primarily emphasized ROS production by NADPH oxidases during trap formation and prey capture(Kriegler et al., 2026; Li et al., 1509030000). Our results identify a complementary role for peroxisomes in shaping the redox environment during CR development. The coordinated induction of genes associated with peroxisome biogenesis, fission, and ROS metabolism during maturation, together with elevated ROS levels following disruption of PEX11-dependent fission, indicates that peroxisome remodeling is closely coupled to redox regulation. The underlying mechanism remains to be established. Peroxisome remodeling could influence ROS levels through coordinated changes in ROS production and detoxification, altered peroxisomal metabolic activity, or redistribution of redox-regulatory capacity as organelles change in number and morphology. Determining how these processes are integrated will be an important direction for future work(X. Chen et al., 2023; Colasante et al., 2025; Fritz et al., 2007; Gu et al., 2023; Liu et al., 2023; van Roermund et al., 2000).

Our results further support a developmental signaling role for ROS during CR maturation. ROS levels increased progressively during ring development and declined rapidly after inflation, revealing a temporally regulated redox trajectory rather than a static redox state. Perturbing this trajectory altered developmental progression: ROS depletion impaired CR development and delayed or compromised inflation competence, whereas elevated ROS associated with impaired peroxisome fission accelerated the acquisition of trapping competence. These findings argue against a simple model in which ROS function uniformly as either positive or negative regulators of CR development. Instead, they suggest that the magnitude and temporal dynamics of ROS are important for coordinating the transition between developmental states. We therefore propose that PEX11-dependent peroxisome remodeling helps establish a permissive redox state that regulates the timing of the transition from immature CR cells to inflation-competent predatory structures. Importantly, this developmental regulation is distinct from the execution of inflation itself: once competence is acquired, peroxisome remodeling primarily affects when the ring can respond to stimulation rather than its final capacity for explosive expansion.

The distinction between developmental timing and morphogenetic output provides a broader framework for understanding how cells prepare for rapid structural transformation. A cell that must execute a near-instantaneous change cannot rely solely on signaling events initiated at the moment of stimulation; it must first establish a physiological state that makes the rapid transition possible. Our findings suggest that programmed organelle remodeling contributes to this preparatory phase by coupling intracellular redox state to developmental competence. In this view, the peroxisome is not simply a metabolic compartment supporting CR development but a dynamically remodeled organelle whose developmental state helps determine when the cell becomes poised for explosive morphogenesis.

More broadly, our study suggests that programmed organelle dynamics can serve as developmental regulators by integrating metabolism, redox signaling, and cellular competence. The conservation of peroxisome biogenesis, fission, and redox-control mechanisms across eukaryotes raises the possibility that related principles may operate in other developmental contexts in which cells must transition rapidly between distinct physiological and structural states. Whether peroxisome remodeling functions as a comparable developmental timing mechanism in other fungal infection structures, predatory organs, or rapidly transforming cells remains an open question. Thus, the CR system provides a tractable model for understanding how developmental programs can use organelle dynamics to prepare cells for extreme and rapid morphogenetic transitions.

## Materials and methods

### Experimental model and study participant details

The wild-type (WT) strain of *Drechslerella dactyloides* was isolated from soil collected in Medog County, Nyingchi, Xizang Autonomous Region, China. Fungal strains were routinely cultured on potato dextrose agar (PDA), corn meal agar (CMA), or water agar (WA) at 25 °C.

*Caenorhabditis elegans* was maintained on nematode growth medium (NGM) agar plates seeded with E. coli OP50 at 25 °C.

### Transcriptome analysis

Clean RNA-seq reads were aligned to the *D. dactyloides* reference genome using HISAT2(Kim et al., 2015), and gene expression was quantified with featureCounts(Liao et al., 2014). Peroxisome-related genes were identified by BLAST searches using peroxisomal proteins from Aspergillus fumigatus as queries. Differential expression analysis was performed using DESeq2. DESeq2-normalized read counts were used to compare transcript abundance for individual genes across different developmental stages, whereas fragments per kilobase of transcript per million mapped reads (FPKM) values were used for comparisons among different genes.

### RNA interference of *Ddpex11*

To silence Ddpex11, a gene-specific hairpin RNA cassette was constructed by inserting the target fragment into the binary vector pAg1-H3-HgR under the control of the *Aspergillus nidulans* trpC promoter and terminator(Zhao et al., 2023) using the QuickChange cloning method. The resulting construct was introduced into *D. dactyloides* by Agrobacterium tumefaciens-mediated transformation (ATMT). Hygromycin B-resistant transformants were screened by PCR, and knockdown efficiency was verified by quantitative reverse transcription-PCR (RT-qPCR).

### Induction and stimulation of inflation of constricting rings

*D. dactyloides* is cultured on cornmeal agar (CMA) medium for approximately two weeks to produce abundant spores. Sterile distilled water is added to the plate, and the spores are scraped off and washed using a spreader. The resulting suspension is filtered through three layers of Miracloth to obtain a spore suspension. Approximately 10⁵ spores are spread onto 90 mm water agar (WA) plates. Alternatively, *D. dactyloides* is cultured on potato dextrose agar (PDA) plates overlaid with cellophane. An appropriate amount of mycelium is scraped into a 1.5 mL Eppendorf tube with two small steel beads, and homogenized in a tissue grinder at 70 Hz for 1 min (repeated three times). The ground mycelium is then spread onto WA plates.

After incubation at 25 °C for 4–5 days, approximately 1,500 nematodes are evenly dropped onto the plates. Immature and mature constricting rings are obtained at 18 and 48 h after nematode induction, respectively.

To stimulate inflation of the constricting rings, 55 °C hot water is directly dropped onto the mycelia.

### Fluorescence microscopy

Mycelia were fragmented and spread onto WA plates overlaid with a coverslip, followed by placement of a sterile cellophane membrane and an additional layer of WA. After incubation at 25 °C for 4 days, the cellophane membrane was removed, and *C. elegans* was added to induce constricting ring formation. Samples were collected at the indicated time points and examined using a fluorescence microscope.

### Quantification of reactive oxygen species

For ROS detection, cultures were prepared as described above. Constricting rings at different developmental stages were incubated with 10μM DCFH-DA in phosphate-buffered saline (PBS) for 30 min at 25 °C in the dark. Samples were then washed with PBS, mounted on glass slides, and imaged under identical laser intensity and exposure settings using a fluorescence microscope. Fluorescence intensity was quantified using ImageJ.

### Ascorbic acid treatment

Ascorbic acid (vitamin) was dissolved in WA medium at the indicated concentrations. Conidia were spread onto cellophane-overlaid WA plates and incubated at 25 °C for 4 days. C. elegans was then added to induce CR formation. At 0, 18, or 48 h after nematode addition, the cellophane membrane carrying the fungal culture was transferred onto WA plates containing ascorbic acid and incubated in the dark for an additional 24 h before microscopic analysis.

### Statistical analysis

All experiments were performed with at least three independent biological replicates. Data are presented as the mean ± standard error of the mean (SEM). Statistical analyses were performed using GraphPad Prism version 8.4.0 (GraphPad Software, San Diego, CA, USA). Differences between groups were evaluated using one-way analysis of variance (ANOVA) followed by Sidak’s multiple comparisons test, two-way ANOVA with Tukey’s multiple comparisons test, or two-tailed unpaired Student’s t test, as appropriate. Statistical significance was defined as P < 0.05 and is indicated as follows: P < 0.05 (*), P < 0.01 (**), P < 0.001 (***), P < 0.0001 (****), or not significant (ns).

## Data availability

The *D. dactyloides* genome sequence generated in our previous study is available in GenBank under accession number JAJTUG000000000(Fan et al., 2025). The transcriptomic datasets analyzed in this study have been deposited in the Genome Sequence Archive (GSA: CRA037582) at the National Genomics Data Center (NGDC)(Zhang et al., 2026). The peroxisomal gene sequences of Aspergillus fumigatus were obtained from PeroxisomeDB(Schlüter et al., 2007). All other data supporting the findings of this study are provided in the article and its supplemental material.

## Author contributions

Chenyu Liu: Data Curation, Formal Analysis, Investigation, Methodology, Software, Validation, Visualization, Writing – Original Draft Preparation, Writing – Review & Editing.

Jinyuan Kang: Investigation.

Liao Zhang: Investigation.

Ying Deng: Investigation.

Zirui Zou: Investigation.

Yani Fan: Investigation.

Meichun Xiang: Funding Acquisition and Discussion

Jie Fan: Discussion and supervision

Shunxian Wang: Funding Acquisition, Project Administration, Supervision, Writing – Review & Editing.

Xingzhong Liu: Funding Acquisition, Project Administration, Supervision, Resources, Writing – Review & Editing.

